# Investigating allele count cutoffs for safe sharing of sequencing-based GWAS summary statistics

**DOI:** 10.64898/2026.12.15.774193

**Authors:** Hongyu Xiao, Sarah A Gagliano Taliun, Daniel Taliun

**Affiliations:** Department of Human Genetics, McGill University, Montreal, Quebec H3A 0C7, Canada; Department of Medicine & Department of Neurosciences, Université de Montréal, Montreal, Quebec H3C 3J7, Canada; Research Centre, Montreal Heart Institute, Montreal, Quebec H1T 1C8, Canada

## Abstract

Sharing summary-level association data has long underpinned genome-wide association studies (GWAS), enabling discoveries through large meta-analyses. High-depth whole-genome sequencing has expanded GWAS to investigate rare variants^1^. Large-scale GWAS software can test associations using rare variants, including REGENIE, which tests variants with an allele count (AC) of ≥5 by default^2^, and REMETA, which uses variants with AC≥1 in gene-burden meta-analyses^3^. However, sharing rare variant summaries in meta-analyses or other downstream analyses raises concerns about participant membership inference. Restrictive sharing policies may hinder rare variant research, whereas permissive policies may increase risks. Evidence-based guidance on AC thresholds for sharing GWAS results remains lacking. We present the GWAS Sharing Assessment Framework (GWAS-SAFE) — a machine-learning approach for quantifying membership inference risk across AC thresholds. Evaluation on real and simulated genomes showed that membership inference risks remain high at AC≥5 even at biobank scale, while AC≥10 or higher may be suitable depending on study size.

## Main Text

Although typical GWAS releases publicly only genetic variant-level summary statistics such as allele count (AC) or allele frequency (AF), prior studies have shown that participant membership inference may still be possible, especially when rare variants are included^4-8^. Starting from a forensic perspective, Homer et al.^4^ demonstrated that inference of an individual’s presence in a genetic dataset, referred to as membership inference, is possible from summary statistics alone given access to individuals’ genotypes. Subsequent work characterized the statistical power and limits of membership inference attacks and extended them to summary-level GWAS data^5,6^. Related vulnerabilities were demonstrated in the Beacon framework^9^ for genomic data discovery, where genetic variant presence/absence responses from a public application programming interface (API) could support membership inference. Bu et al.^8^ extended these variant-based approaches to haplotypes, showing that rare haplotypes could be inferred from allele frequencies or Beacon-type responses without prior access to an individual genome. Previous studies have been instrumental in characterizing possible statistical membership inference attacks, leading to important advances in privacy protection mechanisms, including mitigation strategies for Beacon API^10-12^ and computations on encrypted data^13-17^. However, these studies primarily focused on assessing the effectiveness of attacks or on making attacks more difficult once the data were in the public domain, rather than providing an empirical framework for determining, before data release, how membership inference risk changes across AC thresholds in a specific genetic study given its genetic ancestry and relatedness structure. This limitation is particularly important as sequencing-based GWAS grow in number, in which rare variants may be scientifically informative but highly individual-specific. There is therefore a need for study-specific guidance that enables researchers to balance rare-variant sharing utility against the privacy risks to participants and their relatives.

To fill this gap, we developed the GWAS Sharing Assessment Framework (GWAS-SAFE), a machine-learning (ML) -based tool to help researchers and data custodians assess membership-inference risks across a range of AC thresholds before sharing summary-level results from their genetic dataset. In a nutshell, like previous membership-inference studies, GWAS-SAFE assumes an adversary has access to a target individual’s genome, a publicly released list of genome-wide variants with summary statistics, including AC or AF, in the GWAS of interest, and any other public genetic resource. The adversary can systematically count shared variants between an individual’s genome and GWAS results: more shared variants may indicate a higher likelihood that the individual or their relative is present in the GWAS. Previous studies used likelihood-ratio tests (LRT) to assess whether the observed number of shared variants was consistent with expectations based on known population AF, or more likely to result from membership. In contrast, GWAS-SAFE does not rely on a prespecified probabilistic model of variant sharing under membership; rather, it learns from available genetic data the relationship between shared variant counts and the maximum kinship coefficient between genomes. The learned model can be viewed as a “membership oracle” designed to determine whether the genetic study contains the individual or their relative within a specified relatedness degree (see Online Methods). Its predictive performance provides an empirical measure of susceptibility to membership inference. This measure can inform the choice of a study-specific AC threshold for public release.

To train the model, GWAS-SAFE uses eight features that could be easily derived by an adversary from a target individual’s genome at each AC threshold (see Online Methods): the total number of variants (i.e., biallelic sites with at least one non-reference allele), the number of variants shared with the rarest variants found in the released GWAS, the number of variants absent from the released GWAS, and the first five principal components (PCs) obtained by projection onto a publicly available global reference panel (**Figure 1a**). Shared and absent variant counts capture information previously used in LRT-based membership inference, whereas the PCs account for ancestry-related differences in these quantities. We considered two scenarios for constructing training data with known degrees of relatedness (**Figure 1b**). In the first scenario (S1), pairwise relatedness coefficients and other features were estimated directly among genomes from the target study. This assumes that the adversary has access to a model closely matched to the study population and therefore represents a worst-case scenario. The training examples can also be augmented with genomes simulated from the target study itself. In the second scenario (S2), training examples were generated using simulated genomes together with real genomes from external reference datasets such as the 1000 Genomes Project (1kGP) or the Human Genome Diversity Project (HGDP). This setting more closely reflects the resources that would typically be available to an adversary in practice. In both scenarios, to construct training examples, GWAS-SAFE first splits the provided training genomes, whether simulated or real, into two types of sets (**Figure 1c**): (1) target genomes and corresponding related genomes (≤3^rd^ degree of relatedness); and (2) unrelated genomes (>3^rd^ degree from all other genomes). Then, for each target genome, GWAS-SAFE constructs at least three training examples (**Figure 1d**): (1) target genome against unrelated genomes – no membership; (2) target genome against unrelated genomes with one related genome included – membership of a relative; and (3) target genome against unrelated genomes with the target genome itself included – direct membership. Thus, for each training example, GWAS-SAFE calculates the eight aforementioned features using the target genome and summary-level information from the other genomes at different AC thresholds and assigns the known maximum kinship label between the target and the other genomes as the training label (Online Methods). Once all training examples are constructed, GWAS-SAFE then trains a multilayer perceptron model for each AC threshold and evaluates each model across 20 random 80:20 train–test splits (**Figure 1e**). The model outputs are combined to assess four increasingly broad questions: whether the study contains (i) the target individual; (ii) the target individual or a first-degree relative; (iii) the target individual or a relative within the second degree; and (iv) the target individual or a relative within the third degree.

**Figure 1.**
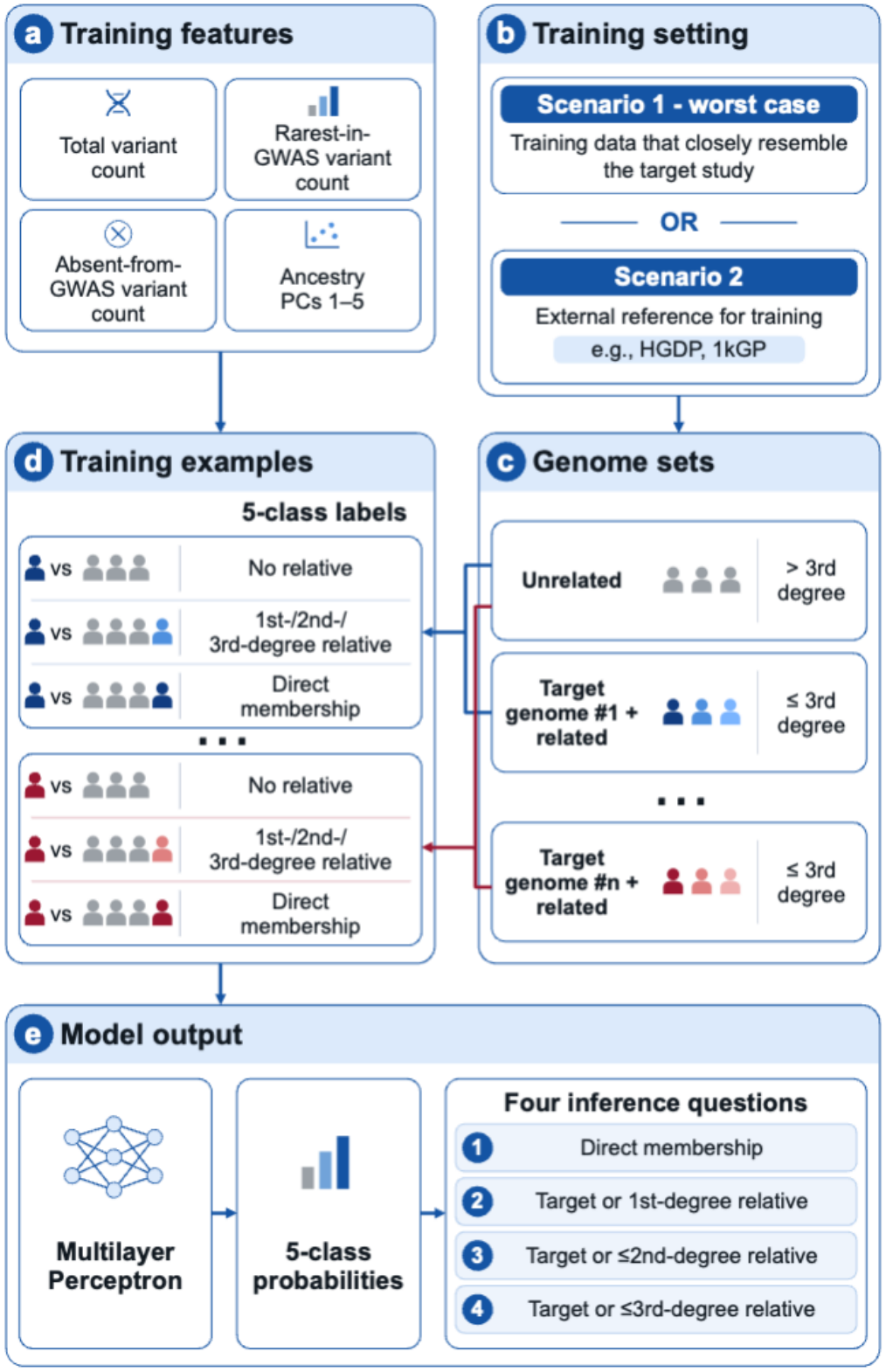
Workflow of GWAS-SAFE.

We used high-depth sequencing data from 3,202 individuals across five super-populations in the 1kGP^18^ as the target study. First, we mimicked the worst-case scenario S1, where GWAS-SAFE identified 3,619 training examples from the target study itself, i.e., 1kGP, and evaluated the four nested membership questions mentioned before. Discrimination was measured by the area under the receiver operating characteristic curve (AUROC). Across 20 random train–test splits, mean AUROC ranged from 0.998 to 1.000 at AC≥1 sharing threshold across the four nested membership questions. Direct membership was completely separated in every split (AUROC=1.000). Mean AUROC decreased to 0.632–0.647 at AC≥15 and 0.520–0.535 at AC≥40 (**Figure 2a**). We also assessed five-class classification on held-out data during model training. At AC≥1 sharing threshold, mean accuracy was 0.981±0.009 and macro-F1 was 0.831±0.045 (mean±s.d., n=20; **Supplementary Table 1**). At AC≥15, these decreased to 0.362±0.039 and 0.263±0.025, respectively, and further to 0.272±0.022 and 0.205±0.016 at AC≥40. For direct membership inference, the F1 score decreased from 0.9997±0.0008 at AC≥1 to 0.459±0.056 at AC≥15 and 0.329±0.049 at AC≥40. When using augmented training, GWAS-SAFE simulated genomes to create 13,434 additional training examples and the mean AUROC increased across all membership questions and ranged from 0.999 to 1.000 at AC≥1, 0.752 to 0.767 at AC≥15, and 0.554 to 0.590 at AC≥40 (**Figure 2b**).

**Figure 2.**
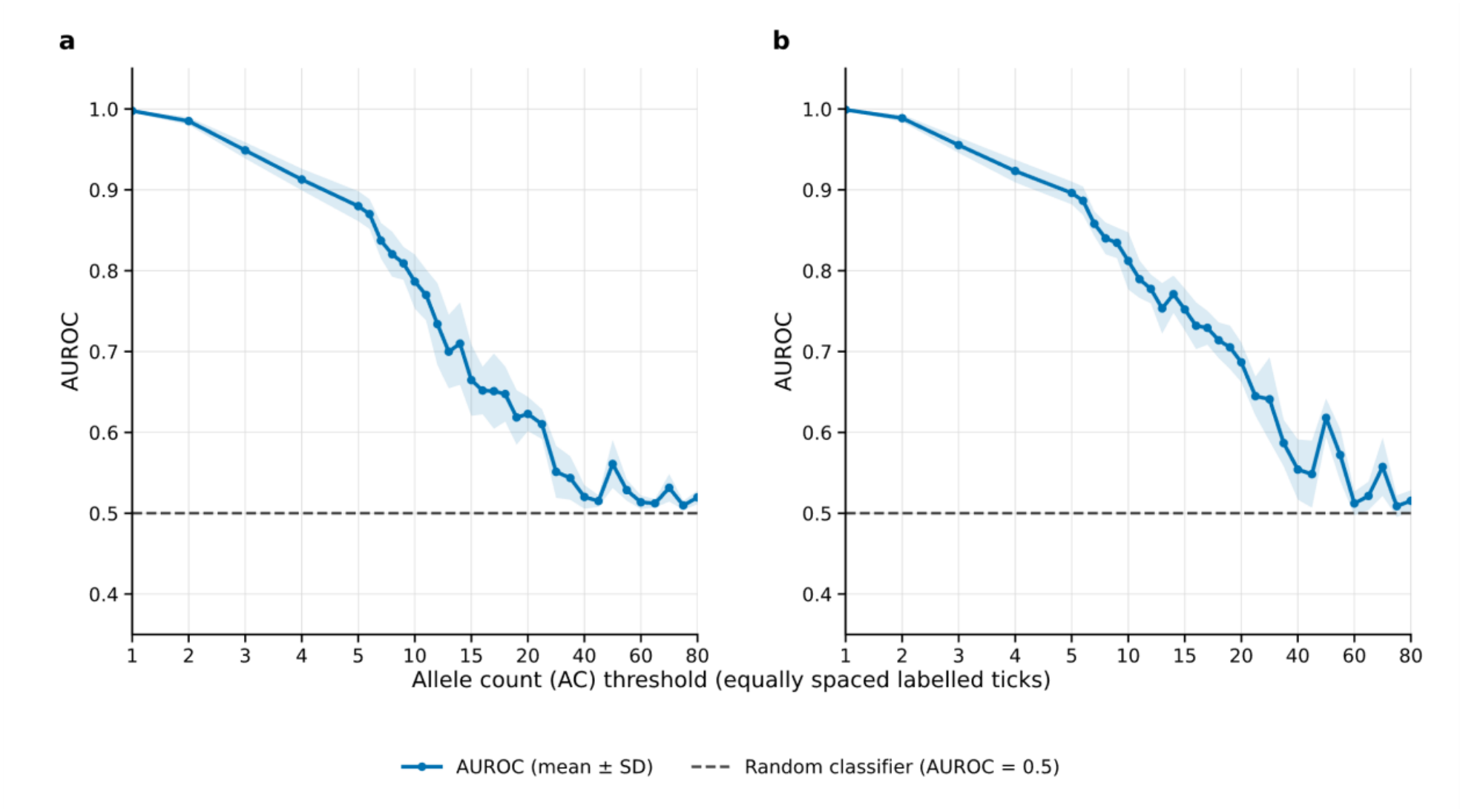
Mean area under the receiver operating characteristic curve (AUROC) for inferring the presence of the target individual or a relative within the third degree across different allele count (AC) thresholds in S1 empirical (a) and augmented (b) analyses. **a**, Model trained exclusively on empirical examples (S1, Empirical). GWAS-SAFE generated 3,619 empirical examples from 1,148 target individuals, comprising 1,148 examples in which the comparison cohort contained the target individual, 1,323 in which it contained a relative of third degree or closer but not the target individual (1,232 1^st^ degree examples, 37 2^nd^ degree examples, and 54 3^rd^ degree examples), and 1,148 in which it contained neither the target individual nor any relative within the third degree. **b**, Model training augmented with 13,434 simulated examples (3,694 1^st^ degree examples, 3,540 2^nd^ degree examples, and 2,990 3^rd^ degree examples) generated using 500 selected founders from the 1kGP (S1, Augmented). In each of 20 repeated evaluations, 20% of the non-founder empirical target individuals were held out for testing, with all examples associated with each held-out target assigned to the test set. In both panels, curves represent the mean area under the receiver operating characteristic curve (AUROC), and shaded bands indicate ±1 s.d. across 20 repeated evaluations. Horizontal dashed lines indicate chance-level discrimination (AUROC=0.5). Both panels share identical axis limits. Labelled allele count (AC) thresholds are equally spaced, with intermediate thresholds positioned linearly between adjacent labelled ticks.

Second, we mimicked scenario S2, where GWAS-SAFE built and used 8,028 training examples (7,880 using simulated genomes) from independent genomes in the publicly available HGDP^19^ to train the model and then test it against our target study (i.e., 1kGP). We used variant calls generated by the gnomAD project for functional equivalence between studies^20^. Mean AUROC across the four nested membership questions was lower than in S1. It remained high at AC≥1 (0.976–0.998), but decreased more rapidly, reaching 0.589–0.595 at AC≥15 and approaching chance levels at AC≥30 (0.507–0.525) (**Figure 3**). Direct membership inference had a higher mean AUROC of 0.998±0.008 at AC≥1 (**Supplementary Figure 3a**).

**Figure 3.**
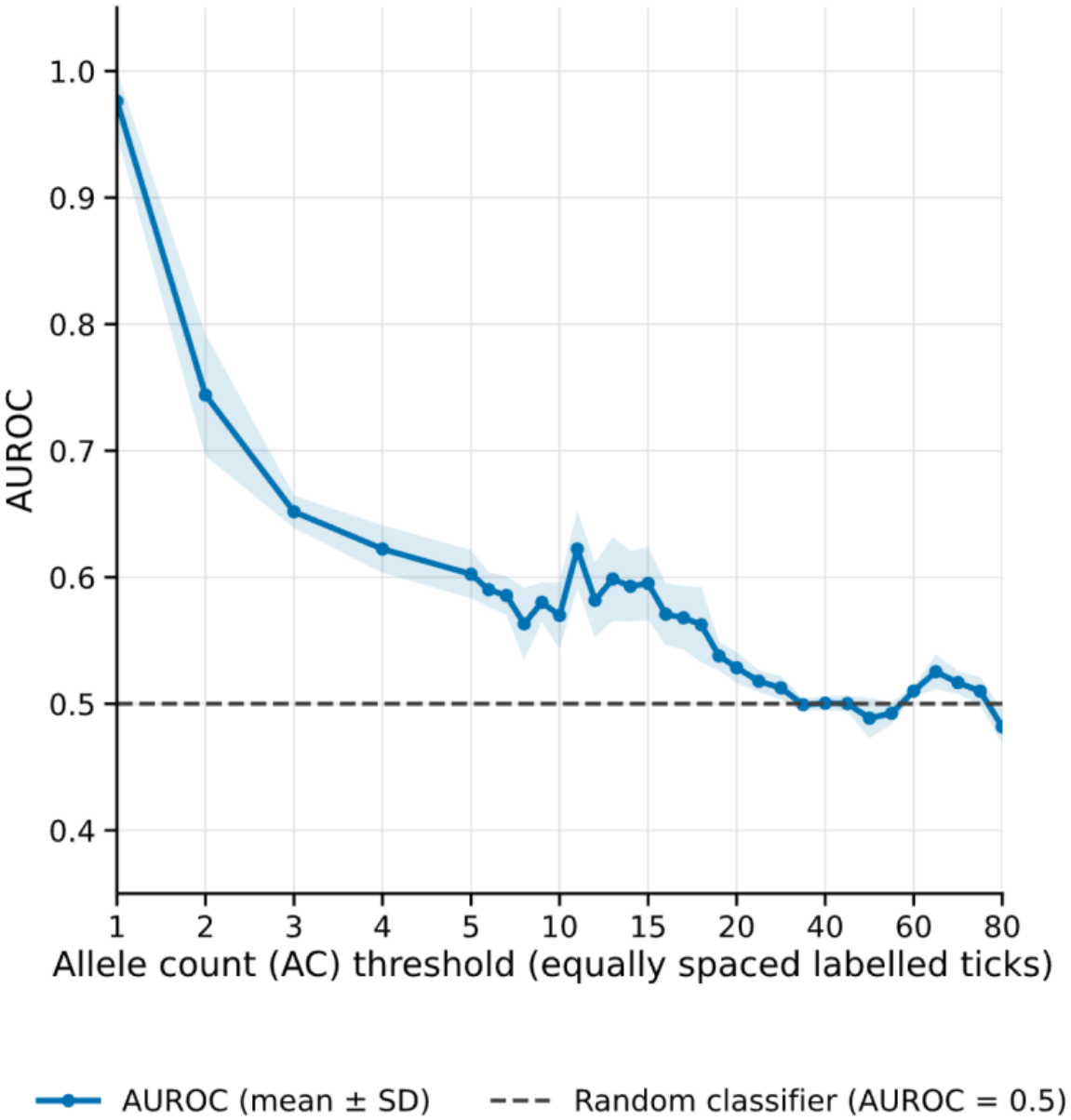
Mean area under the receiver operating characteristic curve (AUROC) for inferring the presence of the target individual or a relative within the third degree across different allele count (AC) thresholds in S2. Model training combined 148 empirical examples from 44 HGDP target individuals with 7,880 simulated examples from 962 target individuals generated using simulation founders selected from HGDP. Models were evaluated on the gnomAD 1kGP subset, comprising 2,749 empirical examples from 714 1kGP target individuals. The gnomAD HGDP subset served as the reference panel for PCA projection of both training and test examples. The 1kGP test set remained fixed across all evaluations and was used neither for training nor for validation. Curves represent the mean AUROC, and shaded bands indicate ±1 s.d. across 20 repeated evaluations. Horizontal dashed lines indicate chance-level discrimination (AUROC=0.5). Labelled AC thresholds are equally spaced, with intermediate thresholds positioned linearly between adjacent labelled ticks.

Finally, we examined the effect of target study size on membership inference using simulated studies of 1,000 to 64,000 unrelated genomes across diverse genetic ancestries. Under S1 (worst case) and ≤3rd-degree membership, as study size increased from 1,000 to 64,000 genomes, membership inference remained effective at lower AC thresholds: mean AUROC decreased from 0.998 to 0.967 at AC≥1, from 0.904 to 0.771 at AC≥5, and from 0.727 to 0.664 at AC≥15 (**Figure 4**). When the nominal sharing threshold was fixed at AF≥1%, AUROC plateaued near 0.5 with increasing sample size (**Supplementary Figure 5**). We fitted a power-law model to extrapolate performance to 500,000 genomes. Although exploratory, these predictions suggest that AUROC may remain relatively high: 0.955 at AC≥1 and 0.640 at AC≥15.

**Figure 4.**
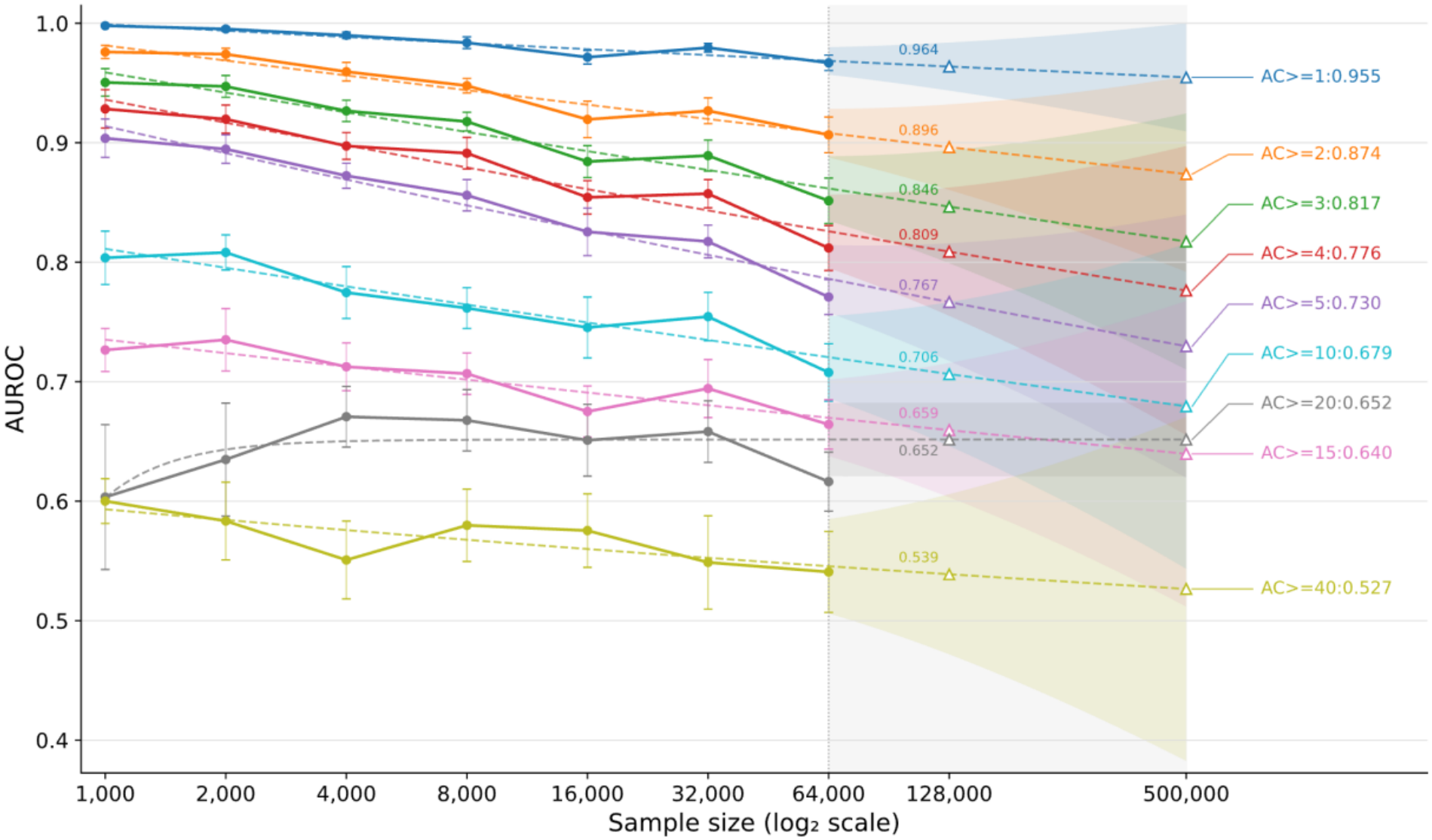
Cohort size and allele-count threshold influence inference by GWAS-SAFE. Mean area under the receiver operating characteristic curve (AUROC) for inferring the presence of the target individual or a relative within the third degree. Filled circles show the mean AUROC across 20 repeats at each AC threshold (1–5, 10, 15, 20 and 40). Error bars show ±1 sample standard deviation. Dashed curves show power-law fits with freely estimated plateaus, giving equal weight to the seven observed cohort means from 1,000 to 64,000 individuals. The dotted vertical line marks 64,000 individuals. Gray shading marks the extrapolation range, and open triangles show fitted means at 128,000 and 500,000 individuals. Colored bands show approximate pointwise 95% intervals for the fitted mean, calculated using the delta method. The horizontal axis uses a log_2_ scale.

In summary, we proposed GWAS-SAFE, a tool for assessing the risk of membership inference before sharing summary-level GWAS results at different AC thresholds. In our first experiment, we used the target study data to build the underlying ML model for membership inference, representing a worst-case scenario in which the adversary has access to data closely resembling the target study, and demonstrated two things: (1) the model is valid and allows near-perfect to very good membership inference when summary statistics for variants at AC≥1 and AC≥15 are shared, respectively; and (2) the use of simulated genomes, enabled by modern bioinformatics tools, further improves the model and, consequently, increases risks. In our second experiment, we demonstrated that it is feasible to train the model on independent public data and simulated data and apply it to infer membership in a target study, representing a more realistic scenario for an adversary, with membership remaining detectable when summary statistics are shared at AC≥2. Finally, our simulations showed that membership inference performance declines as target study size increases, but may still remain above chance even for GWAS comprising 500,000 genomes when summary statistics are shared at AC thresholds from ≥1 to ≥15.

We suggest two broader conclusions. First, publicly available population-based reference datasets, such as 1kGP and HGDP, and potentially simulated genomes, if readily accessible without access control, may provide “turn-key” training data for adversaries to assess membership in other studies. Modern AI agents can make developing and applying inference models using these data relatively easy, even without extensive computational expertise. Thus, even datasets with broad consent for research use may require appropriate safeguards for access to individual-level genomes. Second, for studies requiring privacy, public sharing of summary statistics at the most inclusive threshold (AC≥1) should not be considered, based on all settings and study sizes we evaluated. However, the suitability of higher AC thresholds (e.g., AC≥10, 20, or 40) depends on study size and composition. Our results do not support a universal AC threshold for public release of summary statistics across different studies.

Our work has several limitations. First, GWAS-SAFE assumes near-perfect functional equivalence and harmonization of high-depth WGS data between training and target studies, which can be expected to improve as sequencing technologies and bioinformatics tools advance. Second, limited availability of broadly consented datasets restricted GWAS-SAFE evaluation to 1kGP as the target study, with HGDP providing external training data. Thus, the genetic ancestries represented were limited to those available in 1kGP and HGDP, and GWAS-SAFE assessments in hundreds of thousands of genomes were based on simulated data and further extrapolations. To address this limitation, we release GWAS-SAFE as an open-source tool, enabling data custodians to evaluate it on their own datasets. Third, the scope of GWAS-SAFE is currently restricted to genome-wide summary-level data for autosomal SNVs and does not extend to sex chromosomes, mitochondrial DNA, specific loci of forensic relevance or rare haplotypes, structural variants, or larger DNA rearrangements, which may warrant distinct privacy considerations. We acknowledge that extending risk-assessment tools, GWAS-SAFE or others, to these data types is an important direction for future work. Finally, GWAS-SAFE does not consider non-genetic information that may have been made available about the target study. Triangulating such information with genetic data may further increase membership inference risk, and data custodians using GWAS-SAFE should consider this.

In conclusion, the goal of GWAS-SAFE is to support informed sharing decisions: data custodians may choose to share summary statistics for common variants publicly and use secure data-sharing mechanisms for rare variants.

## Online Methods

### Data

We analysed high-depth whole-genome sequences (WGS) from the 1kGP^18^ and the HGDP^19^. The empirical-only S1 analysis and within-study augmentation S1 analysis used the high-depth WGS 1kGP panel of 3,202 individuals across five super-populations, generated by the New York Genome Center (NYGC)^21^. We used the unphased SNV/indel call set with genotype and functional annotations released on 28 October 2020 (20201028_3202_raw_GT_with_annot; EMBL-EBI accession PRJEB55077).^21^ The external-training analysis (S2) used the HGDP and 1kGP subsets of gnomAD v3.1.2, comprising 828 and 3,202 input individuals, respectively^22^.

### Kinship Estimation and Principal Component Analysis

Analyses used autosomal genotype data (chromosomes 1–22). AC features were calculated from biallelic single-nucleotide variants outside the immunoglobulin and T-cell receptor intervals excluded from analysis, using GRCh38 coordinates (Supplementary Table 2). Missing genotypes were omitted from variant count calculations (i.e., AC). We used PLINK2^23^ to calculate genome-wide KING^24^ kinship coefficients and conduct principal component analysis (PCA). Genome-wide KING kinship coefficients were used to identify third-degree or closer relatives (kinship coefficient≥0.0442). The configured genotype filters for KING and reference PCA were a minor allele frequency of at least 0.01 and a missing-genotype fraction of at most 0.01. Linkage disequilibrium pruning used a 200-kb window and an r^2^ threshold of 0.1. Five projected PCs were used as ancestry covariates. The 1kGP analyses used the configured HGDP/1kGP reference panel, whereas S2 used the gnomAD HGDP panel for both source and test data.

### Construction of Comparison Genome Sets

Individual-level genotypes were used to construct the comparison genome sets. The unrelated genome dataset consisted of individuals absent from all KING pairs with kinship coefficients≥0.0442^24^. ACs were recalculated after sample selection. Target genomes were selected as ID1 in the retained KING pairs. ID1 was assigned to the individual appearing earlier in the original genotype sample order. Genomes appearing only as ID2 were not selected as target genomes to avoid redundancy. For each target genome, comparison genome sets were constructed by adding the target genome itself or the genome of one of its relatives to the unrelated genome dataset, or by leaving it unchanged. ACs were updated according to the added genotype. Missing genotypes contributed zero alternate alleles. The same unrelated genome dataset was used across all examples within each analysis.

### Training Examples

Each target genome contributed one training example per retained relative, one direct membership example and one unrelated example. We defined five model classes based on KING kinship coefficients: direct membership (>0.354), first-degree (0.177–0.354), second-degree (0.0884–<0.177), third-degree (0.0442–<0.0884) and unrelated (<0.0442)^24^. Direct membership and unrelated examples were assigned kinship coefficients of 0.5 and 0, respectively. The direct membership class also covers biological duplicates and monozygotic twins, which may be indistinguishable from direct membership based on genotype data.

### Variant-count Features for Model Training

For each target genome, we identified all variant sites at which it carried at least one copy of the alternate allele. We matched these variants to each corresponding comparison genome set by chromosome, position, reference allele, and alternate allele. At each AC threshold, we counted the variants carried by the target genome whose ACs in the comparison genome set were equal to (rarest-in-GWAS) or below (absent from GWAS) the threshold. Each variant site was counted once, regardless of genotype dosage. Both counts were summed across chromosomes. These two counts were combined with the total number of variants carried by the target genome and its first five projected PCs to obtain eight input features. A separate ML classifier was trained at each AC threshold (1–19 in increments of 1 and 20–80 in increments of 5). Examples with missing features or relationship labels were excluded before training. Individual-level genotypes were used to construct training examples but were not provided directly to the classifier.

### Machine Learning Multilayer Perceptron Model

Models were multilayer perceptrons implemented in TensorFlow/Keras^25^, with three hidden layers of 128, 64, and 32 units with ReLU activation and a five-class softmax output. Hidden-layer weights used L2 regularization with coefficient 10^-5^. Features were standardized using means and variances estimated from the training subset, and the same transformation was applied to validation and test data. Models were trained with categorical cross-entropy, Adam with a learning rate of 10^-3^, batch size 128, and a maximum of 300 epochs. Class weights were inversely proportional to class frequencies in the training subset. Early stopping monitored validation loss with patience 20 and restored the best weights. Validation and test examples were not used to fit the scaler, nor were they used to calculate class weights.

### Model Performance Evaluation

Model discrimination was evaluated using the AUROC for each of the four inference questions. The five model classes were mutually exclusive, and their predicted probabilities summed to one. For direct membership inference, we used the predicted probability of the direct membership class. For the other three questions, we summed the predicted probabilities of direct membership and the relatedness classes up to the corresponding degree. Examples belonging to the included classes were labelled positive and all others negative. AUROC was undefined when either binary class was absent from the test set.

For the five-class classification, we assigned each example to the class with the highest predicted probability. We calculated overall accuracy and class-specific precision, recall, and F1 scores. Macro-recall and macro-F1 were calculated as the unweighted means of the five class-specific recall and F1 scores, respectively. Undefined precision, recall, and F1 scores were set to zero.

Performance metrics were summarized as the mean and sample standard deviation (s.d.) across repeated evaluations, excluding undefined values. The standard deviations reflected variability across evaluations for the given genome panels and splitting procedure and did not represent population-level confidence intervals.

### Tools Used in GWAS-SAFE

The archived Apptainer (Singularity)^26^ image was used for computational reproducibility. It contains Python 3.10.22, SLiM 5.0^27^, PLINK 2.0.0-a.6.32LM^23^, bcftools/HTSlib 1.22^28,29^, TensorFlow 2.17.0^25^, Keras 3.12.4^30^, scikit-learn 1.5.2^31^, NumPy 1.26.4^32^, pandas 2.2.3^33^ and SciPy 1.15.1^34^. KING^24^ coefficients were calculated using PLINK2’s make-king-table implementation. The image checksum and inspection evidence are recorded with the reproducibility files. Saved sample-size run logs identify Nextflow 26.04.4^35^. Host NumPy 1.26.4 and Matplotlib 3.10.0^36^ were used for the current sample-size regression and figures. These recovered environment records do not establish every historical environment used to produce reused feature tables.

### Empirical-only S1 (Worst-Case) Analysis

The empirical-only S1 analysis included 3,619 examples from 1,148 target genomes. We performed 20 random holdouts using seeds 42–61. In each repeat, examples were split at the target genome level (ID1). We assigned examples from 20% of target genomes to the test set using seed *s*. Examples from 20% of the remaining target genomes were assigned to the validation set using seed *s* + 1. All other examples were used for training. This resulted in an approximate 64:16:20 split at the target genome level for training, validation, and testing, respectively. To prevent target-level data leakage, all examples from the same target genome were kept in the same subset. The same split was used across all AC thresholds within each repeat.

### S1 (Worst-Case) Augmented Analysis

We augmented the empirical dataset with simulated relatives generated from 500 simulation founders selected from 1kGP. Simulation founders were selected at evenly spaced ranks of genome-wide heterozygosity. All selected simulation founders were unrelated to one another (pairwise KING kinship coefficients<0.0442). No ancestry-group quotas were imposed. Founder selection preceded the repeated holdouts, and all simulation founders were excluded from the test sets.

We constructed 80 six-founder pedigrees and 10 two-founder sibling pedigrees, with three offspring per mating. In each six-founder pedigree, offspring from the initial founder pair were mated with additional simulation founders over two successive generations. This design generated 1,230 descendants, including 270, 480 and 480 in generations 2, 3 and 4, respectively. We simulated chromosome-specific genotypes in SLiM 5.0^27^ using a neutral, nucleotide-based non-Wright–Fisher model and the predefined pedigrees. The GRCh38 reference FASTA supplied the ancestral sequence. Recombination rates were obtained from genetic maps and converted from cM/Mb to per-base rates by multiplying by 10^-8^. Intermediate interval endpoints were shifted by −2 bp, and the final endpoint was set to the chromosome length minus one. The nucleotide mutation rate was set to 1.24 × 10^-8^ per site per generation^37^. We introduced genotype errors with a probability of 0.001 using random seed 42. Homozygous genotypes were changed to heterozygous genotypes. Heterozygous genotypes were changed to either homozygous genotype with equal probability. The simulated dataset yielded 13,434 examples. The same simulated dataset was used across all repeats.

As in the empirical-only S1 analysis, we performed 20 random holdouts using seeds 42–61. In each repeat, examples from 20% of non-founder empirical target genomes were held out for testing. The remaining empirical examples were combined with all simulated examples. Examples from 20% of the resulting groups were assigned to validation and the remainder to training. The same seed was used for group splitting and model initialization within each repeat. PCA signs were checked against the reference allele weights before combining empirical and simulated features. Feature scaling and class-weight estimation were based on the training subset. Models were trained and validated as described above. At each AC threshold and in every repeat, we verified that no test ID1 was a simulation founder or appeared as an ID1 in the training subset.

### S2 Analysis

The S2 source panel comprised 828 gnomAD HGDP individuals. KING identified 60 pairs with kinship coefficients≥0.0442, yielding 148 empirical examples from 44 target genomes.

We initially reserved 748 individuals with no detected relatives for the unrelated genome dataset. From the other 80 individuals, we selected 38 simulation founders based on genome-wide heterozygosity. An additional 262 simulation founders were selected from the unrelated genome dataset using the same approach. All 300 simulation founders were unrelated to one another. We selected fewer simulation founders than in S1 to account for the smaller sample size of HGDP. The remaining 486 individuals formed the final unrelated genome dataset for empirical example construction. Simulations followed the pedigree design and simulation parameters described for S1. The simulated dataset yielded 7,880 examples. These were combined with the 148 empirical examples, resulting in 8,028 examples for training and validation.

The gnomAD 1kGP dataset provided 2,749 examples from 714 target genomes for external testing. The gnomAD HGDP reference panel was used for PCA projection of both source and external test genomes. PC axes were aligned using reference allele weights before applying source-specific sign corrections.

We repeated the training–validation split and model initialization 20 times using seeds 42–61. The combined empirical and simulated examples were split at the target genome level, with 80% of target genomes assigned to training and 20% to validation. Feature scaling and class-weight estimation were based on the training subset. Models were trained and validated as described above. The external test set remained fixed across all repeats and AC thresholds.

### Model Performance across Cohort Sizes

We simulated seven cohort sizes (1,000, 2,000, 4,000, 8,000, 16,000, 32,000 and 64,000 diploid genomes) using msprime v1.4.1^38^ and tskit v1.0.2^39^. Our demographic model extended the AmericanAdmixture_4B18 model in stdpopsim v0.3.0^40^ to represent 26 ancestry groups, with population proportions following 1kGP Phase 3. These demographic extensions were exploratory and were not fitted to the empirical genome panels. Ancestry simulations used 25 discrete-time Wright–Fisher generations followed by the standard coalescent. Mutations were simulated under the JC69 model at a rate of 1.24 × 10^-8^ per site per generation as in S1. We used chromosome-specific GRCh38 recombination maps and the HGDP strict analysis mask. No explicit family pedigrees were introduced during the initial population simulations. PLINK2 KING detected no pairs with kinship coefficients≥0.0442 within each cohort.

For each cohort size, we selected 300 simulation founders using the heterozygosity-based procedure described above and removed them from the unrelated genome dataset. Pedigree simulations followed the S1 design and generated 738 descendant genomes per cohort. Each source cohort served as its PCA reference panel, with the PLINK2 approximate PCA approach used for cohorts exceeding 5,000 genomes and exact PCA otherwise. Models were trained and evaluated using the repeated holdout procedure described for empirical-only S1.

For each AC threshold (1–5, 10, 15, 20 and 40), we fitted a power-law model with a freely estimated plateau to the mean AUROC for inferring 3^rd^-degree or closer relatives:

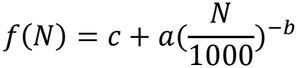

where *N* is the source cohort size, *c* is the plateau, *a* is the amplitude, and *b* is the decay exponent. Parameters were estimated by nonlinear least squares, giving equal weight to the seven cohort means. The plateau was constrained to [0, 1] and the decay exponent to positive values. We extrapolated mean AUROC at cohort sizes of 128,000 and 500,000. Approximate pointwise 95% confidence intervals were calculated using the delta method and Student’s t-distribution with four degrees of freedom. Extrapolated values were not validated in larger cohorts. We also evaluated model performance at a nominal AF threshold of 1% by setting AC thresholds to 0.02N for each source cohort size. Mean AUROC was fitted using the same power-law model.

## Data availability

The 3,202-sample high-coverage 1000 Genomes Project SNV/indel call set is available through the International Genome Sample Resource at https://ftp.1000genomes.ebi.ac.uk/vol1/ftp/data_collections/1000G_2504_high_coverage/working/20201028_3202_raw_GT_with_annot/ and through the European Nucleotide Archive under accession PRJEB55077.

The jointly called whole-genome sequencing variant call format (VCF) files for the Human Genome Diversity Project (HGDP) and the 1000 Genomes Project (1kGP), based on the GRCh38 reference genome, were obtained from the Genome Aggregation Database (gnomAD v3.1.2; https://gnomad.broadinstitute.org/downloads#v3-hgdp-1kg; downloaded from https://storage.googleapis.com/gcp-public-data--gnomad/release/3.1.2/vcf/genomes).

## Code availability

The source code of GWAS-SAFE is publicly available at https://github.com/xiaoh11/GWAS-SAFE.git.

## Acknowledgements

This research was enabled in part by support provided by Calcul Quebec (https://www.calculquebec.ca), the Digital Research Alliance of Canada (https://www.alliancecan.ca) and Secure Data for Health (SD4H, http://www.sd4health.ca/). S.A.G.T. acknowledges salary support from a Fonds de Recherche du Québec–Santé (FRQS; https://frq.gouv.qc.ca) Junior 2 Award (https://doi.org/10.69777/347366). D.T. acknowledges the support of a Natural Sciences and Engineering Research Council of Canada (NSERC) Discovery Grant (RGPIN-2025-06572). H.X. was supported in part by the Canadian Institutes of Health Research (CIHR, PJT-197954). H.X. acknowledges the support of a Fonds de Recherche du Québec–Santé Master’s Research Scholarship (FRQS, 363537).

