## Supplemental Figures and Tables for "Investigating allele count cutoffs for safe sharing of sequencing-based GWAS summary statistics"

#### SUPPLEMENTARY


Hongyu Xiao[1,*], Sarah A Gagliano Taliun[2,3], Daniel Taliun[1,*]

[1] Department of Human Genetics, McGill University, Montreal, Quebec H3A 0C7, Canada

[2] Department of Medicine & Department of Neurosciences, Université de Montréal, Montreal, Quebec H3C 3J7, Canada

[3] Research Centre, Montreal Heart Institute, Montreal, Quebec H1T 1C8, Canada

[*] Correspondence: daniel.taliun@mcgill.ca, hongyu.xiao@mail.mcgill.ca

### Table of Contents



**Supplementary Figures** ... 3

- *Figure 1. S1 empirical analysis* ... 3
- *Figure 2. S1 augmented analysis* ... 4
- *Figure 3. S2 external evaluation on 1kGP* ... 5
- *Figure 4. Principal components of the simulated panel* ... 6
- *Figure 5. AUROC for third-degree or closer relatives at 1% allele frequency* ... 7

**Supplementary Tables** ... 7

- *Table 1. Five-class prediction performance across allele-count thresholds* ... 8
- *Table 2. Excluded immunoglobulin and T-cell receptor intervals* ... 9

### 1 *Supplementary Figures*

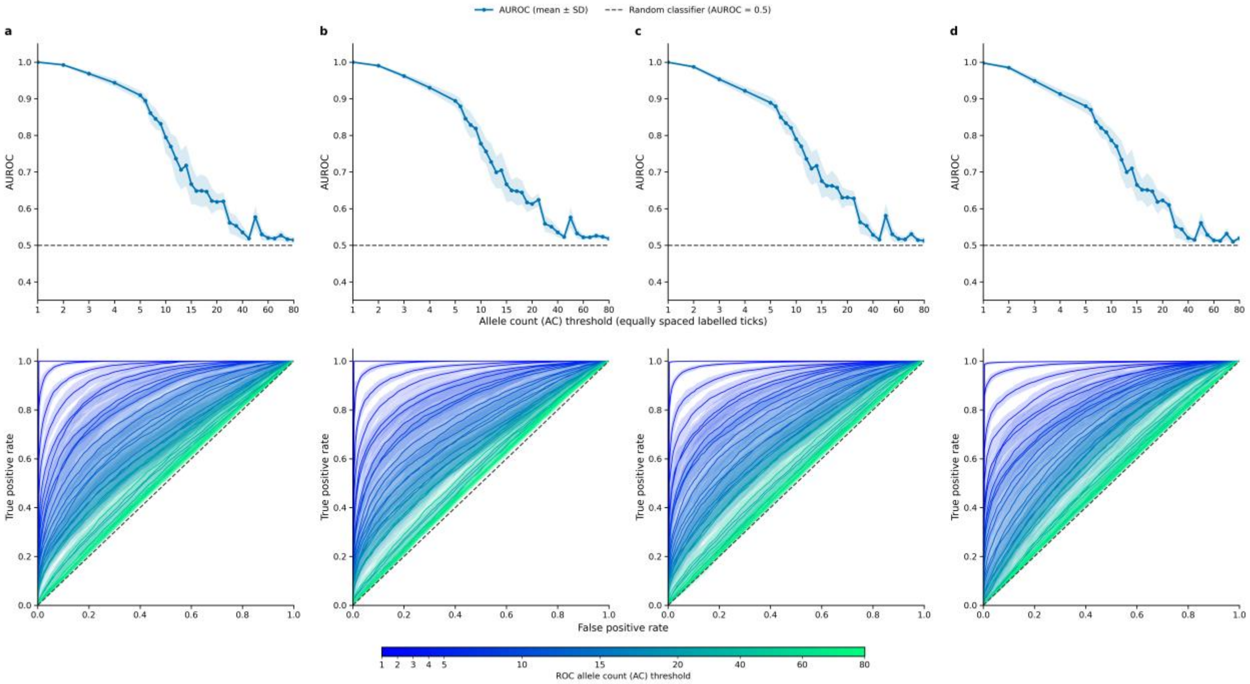



**Supplementary Figure 1. S1 empirical analysis results: membership and relatedness inference using empirical 1kGP data.** Columns **a–d** show whether the comparison genome set contained the target individual **(a)**, the target or a first-degree relative **(b)**, the target or a relative within the second degree **(c)**, or the target or a relative within the third degree **(d)**. Models were trained and evaluated on empirical 1000 Genomes Project (1kGP) data. Each of 20 repeats held out approximately 20% of the 1,148 target individuals for testing. The upper row shows mean AUROC ± one standard deviation (SD) across repeats. The lower row shows mean receiver operating characteristic (ROC) curves with pointwise ± one SD. Both rows show the same 32 allele-count (AC) thresholds through AC = 80. Dashed lines indicate chance performance.

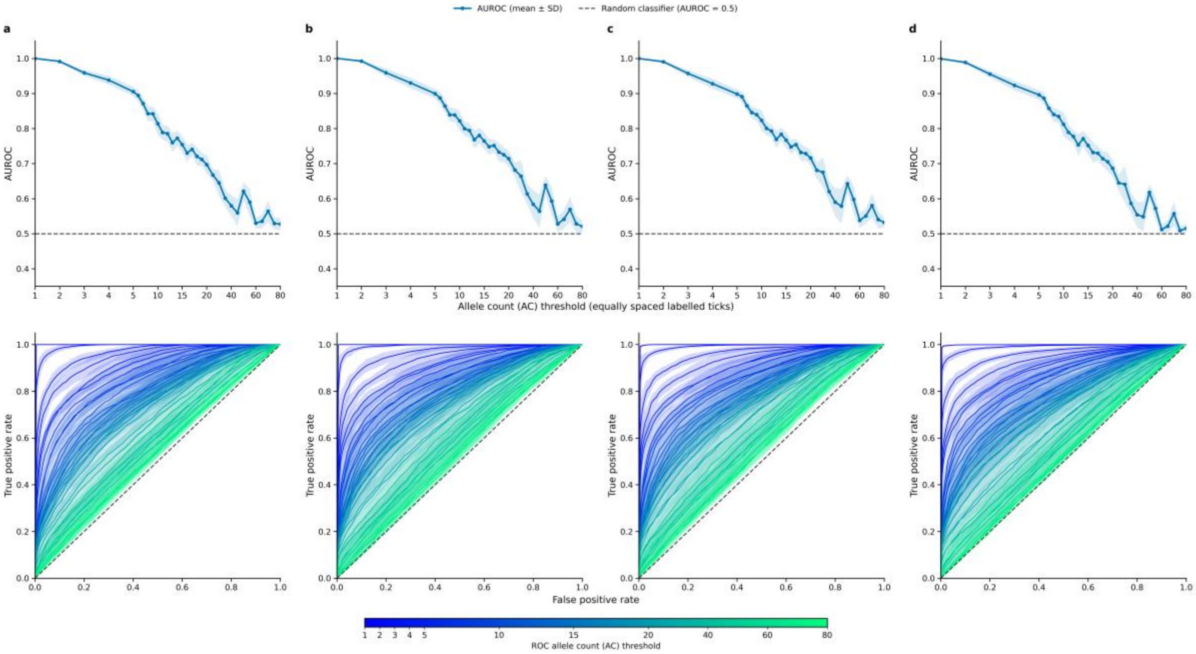


**Supplementary Figure 2. S1 augmented analysis results: membership and relatedness inference with within-study simulation augmentation.** Columns **a–d** show whether the comparison genome set contained the target individual (**a**), the target or a first-degree relative (**b**), the target or a relative within the second degree (**c**), or the target or a relative within the third degree (**d**). Training combined empirical 1kGP examples with simulated examples generated from 500 fixed 1kGP founders. Each of 20 repeats held out 162 of the 810 eligible non-founder targets for testing. The upper row shows mean AUROC ± one SD across repeats. The lower row shows mean ROC curves with pointwise ± one SD. Both rows show the same 32 AC thresholds through AC = 80. Dashed lines indicate chance performance.

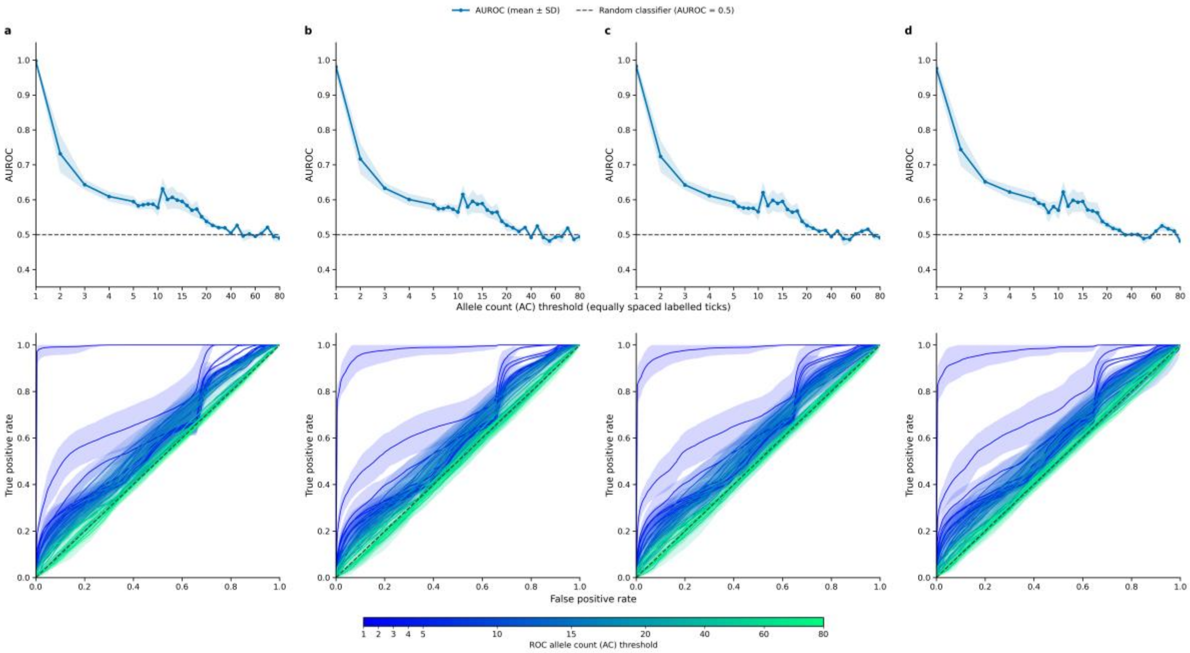


**Supplementary Figure 3. S2 analysis results: external evaluation on 1kGP of models trained on HGDP data.** Columns **a–d** show whether the comparison genome set contained the target individual (**a**), the target or a first-degree relative (**b**), the target or a relative within the second degree (**c**), or the target or a relative within the third degree (**d**). Models were trained on empirical and simulated examples derived from the Human Genome Diversity Project (HGDP) subset of gnomAD. All 20 runs used the same external test set of 2,749 empirical examples from 714 targets in the gnomAD 1kGP subset. The upper row shows mean AUROC ± one SD across runs. The lower row shows mean ROC curves with pointwise ± one SD. Both rows show the same 32 AC thresholds through AC = 80. Dashed lines indicate chance performance.

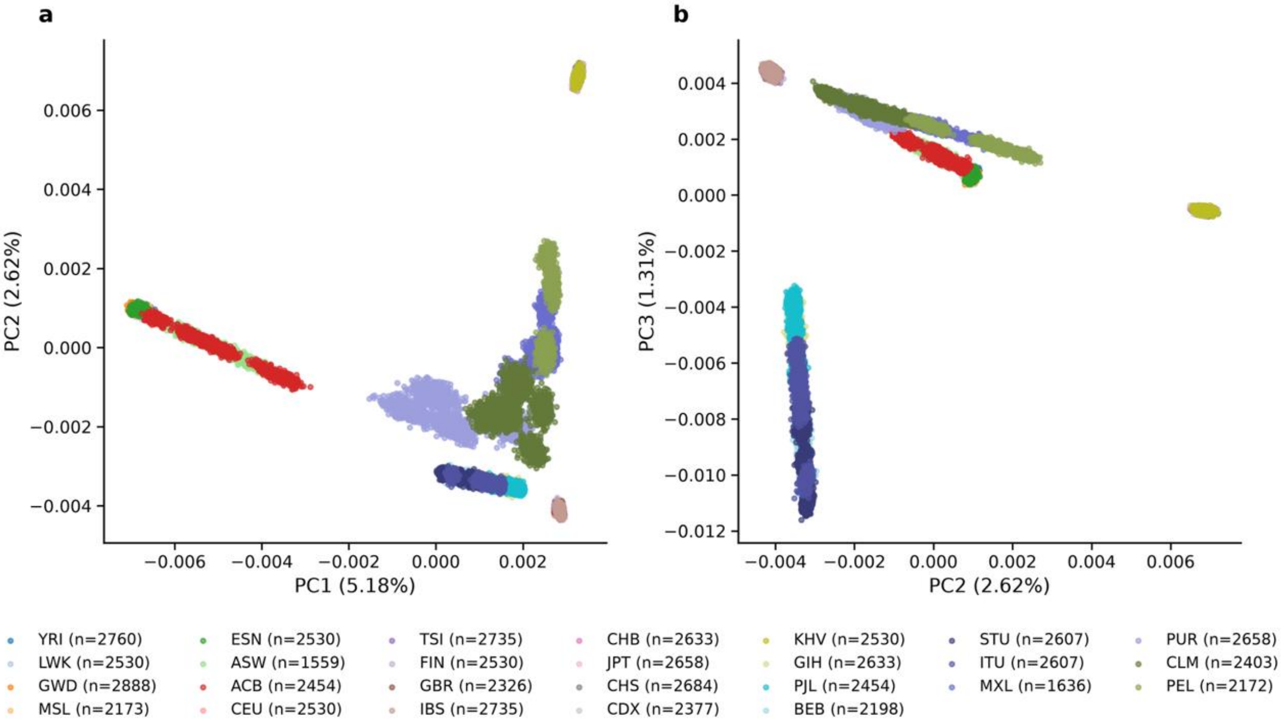


**Supplementary Figure 4. Scatterplot of the first three principal components (PCs) of the simulated panel used for the cohort-size analysis.** **a**, PC1 versus PC2. **b**, PC2 versus PC3. Each point represents one of 64,000 simulated individuals and is coloured by its assigned population. The shared legend gives the sample size for each of the 26 populations. PC1, PC2 and PC3 explain 5.18%, 2.62% and 1.31% of the genetic variance, respectively.

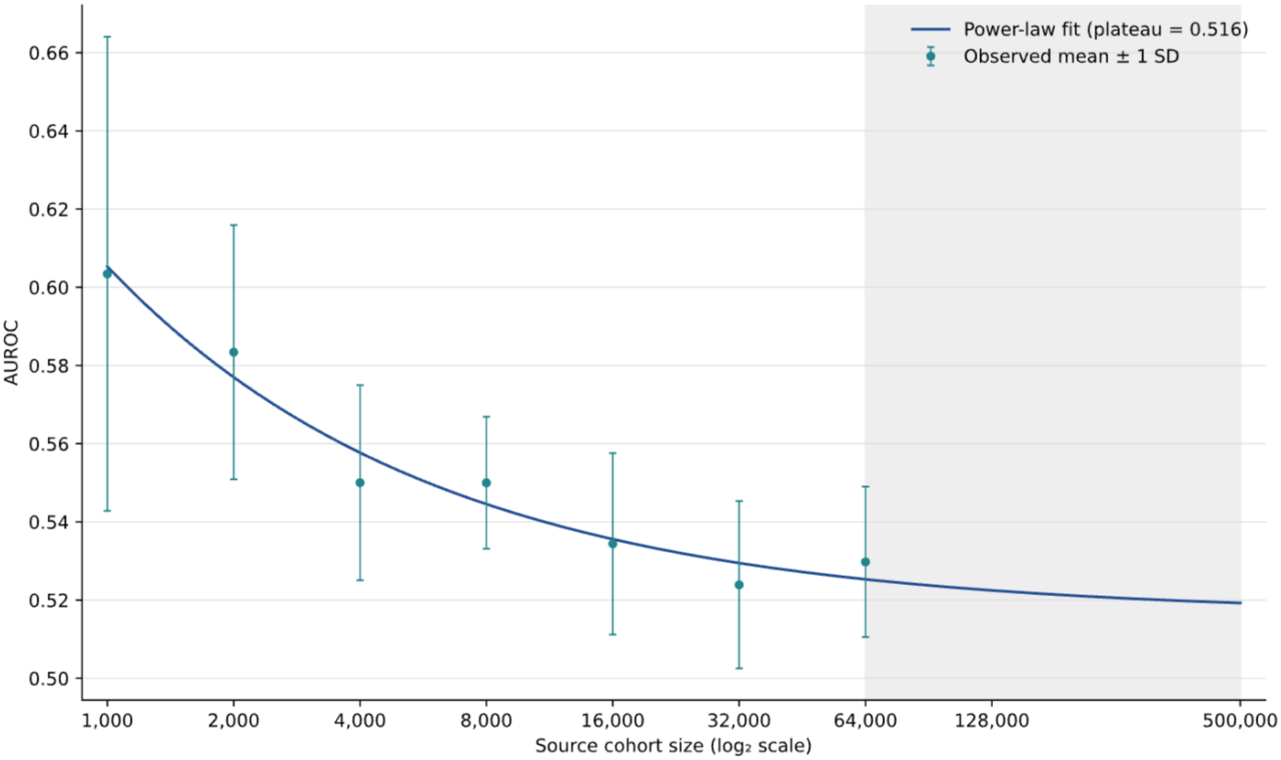


**Supplementary Figure 5. AUROC for inferring the presence of the target individual or a relative within the third degree at a nominal allele frequency of 1%.** Nominal allele frequency equals $AC/(2N)$, where $N$ is the source cohort size. Points and error bars show the mean ± 1 sample standard deviation across 20 repeats per cohort. The power-law fit gives equal weight to all cohort means and estimates the plateau freely. The shaded region marks extrapolation beyond 64,000 samples.

#### *2 Supplementary Tables*

**Supplementary Table 1. Five-class prediction performance across allele-count thresholds.** At each of 32 allele-count (AC) thresholds from 1 to 80, the table reports mean test accuracy, macro-recall, macro-F1 and class-specific F1 scores across 20 evaluation runs. The five classes are direct membership, first-, second- and third-degree relationships, and no relationship within the third degree. Macro-recall and macro-F1 give equal weight to all five classes. S1 empirical used empirical examples from the 1000 Genomes Project (1kGP) and repeated holdouts grouped by target individual. S1 augmented combined empirical and simulated examples and held out non-founder target genomes in each repeat. S2 used empirical and simulated training examples from the Human Genome Diversity Project (HGDP) and evaluated all 20 models on the same external 1kGP test set.

| | S1 empirical | | | | | | | | S1 augmented | | | | | | | | S2 | | | | | | | |
|---|---|---|---|---|---|---|---|---|---|---|---|---|---|---|---|---|---|---|---|---|---|---|---|---|
| AC | Accuracy | Macro-recall | Macro-F1 | Class-specific F1 | | | | | Accuracy | Macro-recall | Macro-F1 | Class-specific F1 | | | | | Accuracy | Macro-recall | Macro-F1 | Class-specific F1 | | | | |
| | | | | Direct | First | Second | Third | Unrelated | | | | Direct | First | Second | Third | Unrelated | | | | Direct | First | Second | Third | Unrelated |
| 1 | 0.981 | 0.849 | 0.831 | 1.000 | 0.998 | 0.678 | 0.503 | 0.977 | 0.973 | 0.856 | 0.805 | 1.000 | 0.997 | 0.602 | 0.453 | 0.971 | 0.624 | 0.538 | 0.474 | 0.955 | 0.427 | 0.037 | 0.107 | 0.843 |
| 2 | 0.861 | 0.678 | 0.614 | 0.933 | 0.858 | 0.223 | 0.168 | 0.889 | 0.827 | 0.636 | 0.576 | 0.934 | 0.843 | 0.109 | 0.117 | 0.875 | 0.370 | 0.322 | 0.247 | 0.532 | 0.123 | 0.034 | 0.036 | 0.511 |
| 3 | 0.765 | 0.601 | 0.536 | 0.866 | 0.743 | 0.155 | 0.116 | 0.800 | 0.716 | 0.534 | 0.490 | 0.842 | 0.711 | 0.075 | 0.048 | 0.774 | 0.311 | 0.257 | 0.184 | 0.423 | 0.024 | 0.006 | 0.027 | 0.438 |
| 4 | 0.682 | 0.565 | 0.480 | 0.806 | 0.634 | 0.132 | 0.110 | 0.720 | 0.675 | 0.470 | 0.448 | 0.807 | 0.638 | 0.046 | 0.025 | 0.725 | 0.281 | 0.223 | 0.158 | 0.359 | 0.013 | 0.000 | 0.020 | 0.396 |
| 5 | 0.620 | 0.527 | 0.441 | 0.745 | 0.545 | 0.139 | 0.094 | 0.679 | 0.617 | 0.430 | 0.408 | 0.748 | 0.549 | 0.062 | 0.011 | 0.671 | 0.273 | 0.212 | 0.147 | 0.345 | 0.005 | 0.000 | 0.006 | 0.380 |
| 6 | 0.591 | 0.511 | 0.418 | 0.728 | 0.506 | 0.105 | 0.091 | 0.661 | 0.612 | 0.412 | 0.397 | 0.744 | 0.539 | 0.035 | 0.010 | 0.655 | 0.273 | 0.211 | 0.147 | 0.346 | 0.005 | 0.000 | 0.005 | 0.379 |
| 7 | 0.540 | 0.473 | 0.384 | 0.684 | 0.448 | 0.092 | 0.076 | 0.618 | 0.578 | 0.385 | 0.372 | 0.707 | 0.493 | 0.038 | 0.012 | 0.610 | 0.274 | 0.212 | 0.145 | 0.343 | 0.000 | 0.000 | 0.002 | 0.378 |
| 8 | 0.517 | 0.455 | 0.367 | 0.654 | 0.416 | 0.081 | 0.088 | 0.597 | 0.521 | 0.343 | 0.331 | 0.673 | 0.401 | 0.022 | 0.002 | 0.557 | 0.260 | 0.212 | 0.143 | 0.347 | 0.000 | 0.000 | 0.017 | 0.350 |
| 9 | 0.507 | 0.449 | 0.360 | 0.647 | 0.406 | 0.076 | 0.082 | 0.588 | 0.538 | 0.356 | 0.344 | 0.670 | 0.424 | 0.019 | 0.020 | 0.586 | 0.275 | 0.214 | 0.146 | 0.336 | 0.000 | 0.000 | 0.002 | 0.391 |
| 10 | 0.475 | 0.429 | 0.336 | 0.602 | 0.356 | 0.069 | 0.076 | 0.578 | 0.513 | 0.344 | 0.324 | 0.640 | 0.380 | 0.022 | 0.025 | 0.555 | 0.277 | 0.218 | 0.149 | 0.354 | 0.000 | 0.000 | 0.011 | 0.378 |
| 11 | 0.451 | 0.418 | 0.321 | 0.565 | 0.327 | 0.070 | 0.071 | 0.570 | 0.474 | 0.315 | 0.296 | 0.616 | 0.336 | 0.016 | 0.017 | 0.498 | 0.305 | 0.239 | 0.162 | 0.414 | 0.000 | 0.000 | 0.011 | 0.386 |
| 12 | 0.425 | 0.406 | 0.304 | 0.537 | 0.316 | 0.072 | 0.067 | 0.530 | 0.476 | 0.313 | 0.296 | 0.604 | 0.329 | 0.025 | 0.000 | 0.523 | 0.286 | 0.223 | 0.151 | 0.344 | 0.000 | 0.000 | 0.008 | 0.401 |
| 13 | 0.392 | 0.389 | 0.283 | 0.484 | 0.286 | 0.072 | 0.066 | 0.506 | 0.442 | 0.294 | 0.275 | 0.581 | 0.298 | 0.019 | 0.009 | 0.470 | 0.295 | 0.233 | 0.158 | 0.389 | 0.000 | 0.000 | 0.016 | 0.384 |
| 14 | 0.400 | 0.397 | 0.289 | 0.507 | 0.284 | 0.079 | 0.065 | 0.511 | 0.467 | 0.302 | 0.288 | 0.592 | 0.314 | 0.014 | 0.007 | 0.515 | 0.299 | 0.235 | 0.159 | 0.403 | 0.000 | 0.000 | 0.013 | 0.378 |
| 15 | 0.362 | 0.374 | 0.263 | 0.459 | 0.269 | 0.067 | 0.065 | 0.456 | 0.444 | 0.307 | 0.278 | 0.568 | 0.276 | 0.028 | 0.022 | 0.494 | 0.291 | 0.232 | 0.154 | 0.345 | 0.000 | 0.000 | 0.017 | 0.407 |
| 16 | 0.354 | 0.378 | 0.260 | 0.441 | 0.275 | 0.069 | 0.070 | 0.446 | 0.421 | 0.302 | 0.267 | 0.554 | 0.273 | 0.033 | 0.032 | 0.444 | 0.277 | 0.221 | 0.145 | 0.316 | 0.000 | 0.000 | 0.018 | 0.393 |
| 17 | 0.352 | 0.370 | 0.257 | 0.449 | 0.281 | 0.064 | 0.068 | 0.424 | 0.427 | 0.303 | 0.271 | 0.560 | 0.282 | 0.038 | 0.012 | 0.463 | 0.275 | 0.219 | 0.144 | 0.325 | 0.000 | 0.000 | 0.012 | 0.383 |
| 18 | 0.353 | 0.378 | 0.260 | 0.435 | 0.280 | 0.070 | 0.066 | 0.448 | 0.405 | 0.274 | 0.250 | 0.544 | 0.239 | 0.020 | 0.008 | 0.439 | 0.270 | 0.216 | 0.134 | 0.255 | 0.000 | 0.000 | 0.017 | 0.398 |
| 19 | 0.330 | 0.359 | 0.245 | 0.416 | 0.277 | 0.065 | 0.061 | 0.404 | 0.397 | 0.280 | 0.245 | 0.535 | 0.222 | 0.025 | 0.018 | 0.423 | 0.263 | 0.211 | 0.142 | 0.320 | 0.000 | 0.000 | 0.017 | 0.373 |
| 20 | 0.329 | 0.358 | 0.246 | 0.412 | 0.281 | 0.065 | 0.068 | 0.403 | 0.389 | 0.284 | 0.244 | 0.528 | 0.237 | 0.046 | 0.009 | 0.400 | 0.258 | 0.206 | 0.122 | 0.371 | 0.000 | 0.000 | 0.012 | 0.227 |
| 25 | 0.322 | 0.359 | 0.241 | 0.406 | 0.289 | 0.065 | 0.068 | 0.376 | 0.363 | 0.275 | 0.226 | 0.498 | 0.214 | 0.039 | 0.007 | 0.371 | 0.219 | 0.194 | 0.118 | 0.340 | 0.000 | 0.001 | 0.021 | 0.227 |
| 30 | 0.292 | 0.342 | 0.219 | 0.362 | 0.293 | 0.067 | 0.063 | 0.308 | 0.358 | 0.268 | 0.223 | 0.467 | 0.181 | 0.045 | 0.016 | 0.406 | 0.223 | 0.203 | 0.114 | 0.359 | 0.000 | 0.001 | 0.025 | 0.183 |
| 35 | 0.286 | 0.328 | 0.214 | 0.352 | 0.298 | 0.063 | 0.059 | 0.297 | 0.320 | 0.262 | 0.202 | 0.427 | 0.199 | 0.047 | 0.020 | 0.318 | 0.246 | 0.196 | 0.133 | 0.305 | 0.000 | 0.000 | 0.009 | 0.352 |
| 40 | 0.272 | 0.323 | 0.205 | 0.329 | 0.298 | 0.061 | 0.064 | 0.273 | 0.299 | 0.240 | 0.182 | 0.382 | 0.176 | 0.039 | 0.017 | 0.296 | 0.238 | 0.197 | 0.105 | 0.377 | 0.000 | 0.001 | 0.010 | 0.136 |
| 45 | 0.262 | 0.320 | 0.199 | 0.294 | 0.316 | 0.062 | 0.060 | 0.260 | 0.293 | 0.236 | 0.181 | 0.348 | 0.202 | 0.027 | 0.015 | 0.313 | 0.249 | 0.199 | 0.135 | 0.305 | 0.000 | 0.000 | 0.011 | 0.357 |
| 50 | 0.296 | 0.347 | 0.223 | 0.371 | 0.294 | 0.069 | 0.061 | 0.322 | 0.344 | 0.266 | 0.216 | 0.439 | 0.220 | 0.045 | 0.017 | 0.358 | 0.214 | 0.187 | 0.118 | 0.242 | 0.012 | 0.002 | 0.015 | 0.317 |
| 55 | 0.266 | 0.321 | 0.197 | 0.317 | 0.304 | 0.061 | 0.052 | 0.249 | 0.309 | 0.256 | 0.202 | 0.390 | 0.239 | 0.034 | 0.029 | 0.317 | 0.246 | 0.200 | 0.097 | 0.397 | 0.002 | 0.001 | 0.009 | 0.075 |
| 60 | 0.264 | 0.326 | 0.198 | 0.306 | 0.304 | 0.062 | 0.062 | 0.255 | 0.275 | 0.242 | 0.180 | 0.319 | 0.256 | 0.047 | 0.009 | 0.272 | 0.259 | 0.200 | 0.133 | 0.369 | 0.000 | 0.000 | 0.000 | 0.296 |
| 65 | 0.260 | 0.321 | 0.195 | 0.297 | 0.304 | 0.061 | 0.060 | 0.254 | 0.282 | 0.243 | 0.184 | 0.328 | 0.229 | 0.047 | 0.010 | 0.304 | 0.204 | 0.201 | 0.098 | 0.354 | 0.000 | 0.000 | 0.028 | 0.110 |
| 70 | 0.270 | 0.323 | 0.204 | 0.307 | 0.301 | 0.061 | 0.054 | 0.295 | 0.295 | 0.248 | 0.183 | 0.357 | 0.176 | 0.039 | 0.011 | 0.331 | 0.199 | 0.204 | 0.119 | 0.295 | 0.000 | 0.000 | 0.024 | 0.276 |
| 75 | 0.259 | 0.321 | 0.195 | 0.294 | 0.309 | 0.063 | 0.060 | 0.251 | 0.275 | 0.241 | 0.178 | 0.331 | 0.241 | 0.041 | 0.014 | 0.261 | 0.225 | 0.199 | 0.097 | 0.373 | 0.025 | 0.001 | 0.018 | 0.068 |
| 80 | 0.265 | 0.323 | 0.200 | 0.277 | 0.319 | 0.066 | 0.056 | 0.282 | 0.279 | 0.249 | 0.186 | 0.289 | 0.259 | 0.065 | 0.009 | 0.308 | 0.234 | 0.204 | 0.096 | 0.389 | 0.008 | 0.004 | 0.014 | 0.067 |

**Supplementary Table 2. Immunoglobulin and T-cell receptor intervals excluded from allele-count feature calculation.** Biallelic single-nucleotide variants within any of the seven listed intervals were excluded. Coordinates are given on GRCh38 and are 1-based and inclusive at both endpoints.

| | | | GRCh38 coordinates | |
|---|---|---|---|---|
| **Region** | **Locus** | **Chromosome** | **Start (bp)** | **End (bp)** |
| Immunoglobulin | IGK | 2 | 88,857,161 | 89,330,429 |
| Immunoglobulin | IGK | 2 | 89,851,791 | 90,235,370 |
| T-cell receptor | TRG | 7 | 38,239,580 | 38,378,804 |
| T-cell receptor | TRB | 7 | 142,300,924 | 142,813,399 |
| T-cell receptor | TRA/TRD | 14 | 22,096,032 | 22,469,698 |
| Immunoglobulin | IGH | 14 | 105,586,889 | 106,875,071 |
| Immunoglobulin | IGL | 22 | 22,030,934 | 22,923,034 |
